# Talin isoforms confer specificity in integrin-β subunit recognition and cellular function

**DOI:** 10.64898/2026.12.13.773665

**Authors:** Tong Gao, Nicholas A. Maskalenko, Ileana Gonzalez, Arsenii Dublin, Baihao Su, Kerry S. Campbell, Jinhua Wu

**Affiliations:** Molecular Therapeutics Program, Fox Chase Cancer Center, Philadelphia, PA 19111, USA

## Abstract

**Highlights:**

- First structure of an intact talin FERM head bound to an integrin β tail spanning JM-NPxY.
- β2 and β7 favor a Mode B talin-2 conformation distinct from β3 in Mode A
- Talin-2-specific S392 mediates conserved interactions with β2 and β7 integrin tails.
- Talin isoform-specific recognition of β2 regulates NK cell-mediated cytotoxicity

Talin binding to integrin β cytoplasmic tails is central to integrin activation, but the structural basis for selective recognition by talin isoforms remains unclear. Here, we report the first structure of an intact talin head bound to a complete integrin talin-binding segment containing both the juxtamembrane and NPxY regions. Structures of the talin-2 head domain (T2HD) bound to β2, β3, and β7 reveal two distinct recognition modes. β2 and β7 share a Mode B conformation with closely positioned F2 and F3 domains, whereas β3 adopts a distinct Mode A conformation. β2 and β7 form a conserved interaction with talin-2 S392, an isoform-specific residue at the integrin-binding interface. Biochemical analyses reveal distinct integrin-binding preferences of talin isoforms. NK-cell cytotoxicity assays demonstrate that talin-2 S392 contributes to β2-dependent immune-cell function. Together, these findings establish a structural basis for talin isoform-specific integrin recognition and its functional significance. Integrin activation is essential for cell adhesion, migration, and immune function, yet how distinct talin isoforms selectively recognize integrin β subunits remains poorly understood.

**Significance Statement:** Integrin activation is essential for cell adhesion, migration, and immune function. However, how two highly conserved talin isoforms selectively recognize integrin β subunits remains poorly understood. Here, we report the first crystal structure of talin head bound to an extended integrin β tail encompassing the entire talin-binding segment with both the juxtamembrane and NPxY regions. Additional talin-2 structures with β3 and β7 reveal that β2 and β7 favor a conformation distinct from β3. We further identified talin-2-specific Ser392 as a molecular determinant for β2 and β7 recognition and demonstrate that isoform-specific β2 recognition regulates natural killer cell-mediated cytotoxicity. These findings establish a molecular basis for talin isoform specificity and suggest a specialized role for talin-2 in immune cell integrin signaling.

## Introduction

Integrins are heterodimeric transmembrane receptors that connect the extracellular environment and the intracellular cytoskeleton. Integrins regulate cell adhesion, migration, cytoskeletal organization and cellular force transmission via bidirectional inside-out and outside-in signaling.^1, 2^ In leukocytes, tightly controlled integrin activation enables the transition from circulation to adhesive states required for immune-cell interactions, and trafficking into sites of inflammation.^3, 4^ Among leukocyte integrins, the β2 family, including LFA-1 (αLβ2) and Mac-1 (αMβ2), has particularly prominent roles in these processes.^5^ In addition, β7-containing integrins also regulate lymphocyte trafficking and tissue-specific homing.^6^ Thus, precise control of integrin activation is fundamental to immune-cell function.

Talin plays a central role in regulating integrin activation and signaling.^7, 8^ Binding of the talin head domain to the cytoplasmic tail of integrin β subunits is a key step in inside-out activation that destabilizes interactions of integrin αβ chains and induces conformational changes of integrin ectodomains.^7, 9^ Talin head contains F0, F1, F2, and F3 subdomains that form a FERM-domain architecture.^10–13^ The FERM-folded talin head engages with β2 and β3 integrin via distinct conformational modes.^10^ The F3 subdomain is the main binding site for the conserved juxtamembrane (JM) and the membrane-proximal NPxY motif of integrin β tails.^14, 15^ The extended interaction involving both JM and NPxY regions and the distinct modes of talin head domain may encode specificity in the recognition of distinct integrin species by different talin isoforms.^16^

Vertebrates express two talin isoforms, talin-1 and talin-2, encoded by TLN1 and TLN2, respectively.^17^ Human talin-1 and talin-2 share 76% amino-acid sequence identity and have the same overall domain organization. Nevertheless, genetic and biochemical studies indicate that they are not functionally interchangeable.^17–19^ Talin-1 is broadly expressed and serves essential functions in integrin activation, whereas talin-2 exhibits a distinct tissue-expression pattern and can support adhesive functions that differ from those of talin-1.^17, 18^ Notably, loss of talin-2 impaired αLβ2- and α4β7-dependent ligand binding in T cells despite the presence of talin-1, suggesting an isoform-specific role of talin-2 in immune cells.^20^ These observations suggest that the two talin isoforms do not function redundantly and may fine-tune integrin signaling in an isoform- and cell-dependent manner. However, the molecular basis by which the two talin isoforms distinguish different integrin β species remains poorly understood. Defining this interaction by structural studies is therefore critical for understanding how specificity is encoded in the talin-integrin signaling.

Existing structures have provided only partial views of the full interaction. Structures containing an intact talin head have defined recognition of β-integrin NPxY-containing regions, including complexes with β3 and β2, but these integrin constructs lacked the complete JM region.^10, 12^ Conversely, the structures of the talin F3 subdomain bound to integrin-β cytoplasmic tail captured both JM and NPxY interactions but lacked the full architecture of the talin head.^14, 21^ Thus, no previous structure has simultaneously captured an intact talin head and a complete integrin talin-binding segment extending from the JM region through the NPxY motif. Thus, it remains unclear how different integrin β tails interact with the intact talin head and whether their sequence differences lead to distinct talin conformations.

Here, we report the first structure of an intact FERM-folded talin head in complex with a complete integrin talin-binding segment including both the JM and NPxY regions. The 2.1-Å structure of the talin-2 head domain (T2HD) bound to integrin β2 provides a complete view of the extended β2:talin interface within the intact talin FERM architecture. We also determined structures of T2HD bound to the NPxY-containing regions of integrins β3 and β7, allowing direct comparison of talin-2 recognition of different integrin β tails. Together with comparisons to talin-1, these structures reveal both talin isoform- and integrin-specific features of the interaction. Our structural and biochemical data suggest that β2 and β7 are associated with closely related talin-2 conformations that differ substantially from the β3-bound conformation. We further identified an isoform-specific determinant in talin-2 that contributes to β2 and β7 recognition, and demonstrated that talin-2 supports NK cell cytotoxicity more effectively, consistent with its preferential interaction with integrin β2. These findings provide a structural basis for understanding how integrin β-subunit identity and talin isoform usage may contribute to the specificity of adhesion signaling, linking molecular mechanisms to the related biological roles of these integrins in hematopoietic and immune cells.

## Results

### Structure of the talin-2 head domain in complex with the full talin-binding segment in β2 integrin

Previous structural studies have established how integrin cytoplasmic tails engage the F3 domain of talin, including structures of talin-1 bound to β3 and β2 integrin tails.^7, 14, 21^ However, these structures were determined using the NPxY region of integrin-β tails that did not include the juxtamembrane (JM) region. Structures containing an extended integrin β tail including both the JM and NPxY regions have been determined with only the F2F3 subdomains of talin rather than the intact talin head FERM domain.^14^ Structural information for the intact talin-2 head is also limited compared with talin-1, which is particularly important for unveiling the molecular basis for their isoform-dependent functions. Thus, obtaining a structure capturing a full-length talin-2 head and a complete talin-binding segment of an integrin β subunit, including both the JM and membrane-distal NPxY-containing regions, would provide essential insight into the molecular basis of talin-integrin recognition and isoform specificity. To obtain a more complete structural view of the talin:integrin interaction, we employed a fusion strategy in which the β2 cytoplasmic segment containing the JM and NPxY regions was fused to the N terminus of the talin-2 head domain (T2HD), preceding the F0 domain. We determined the crystal structure of this single polypeptide at 2.1-Å resolution (**Fig. 1A**). In the crystal lattice, the β2 segment from one fusion molecule engages the F3 domain of a neighboring T2HD molecule, forming the β2:T2HD complex. The structure provides a well-resolved view of the extended β2:talin-2 interaction. In particular, the T2HD adopts the characteristic FERM-domain architecture, comprising the F0, F1, F2, and F3 subdomains, with the β2 cytoplasmic tail interacting with the F3 subdomain (**Fig. 1A**). The high-resolution structure provides well-defined structural information for the β2-binding region and its surrounding interdomain architecture.

**Figure 1.**
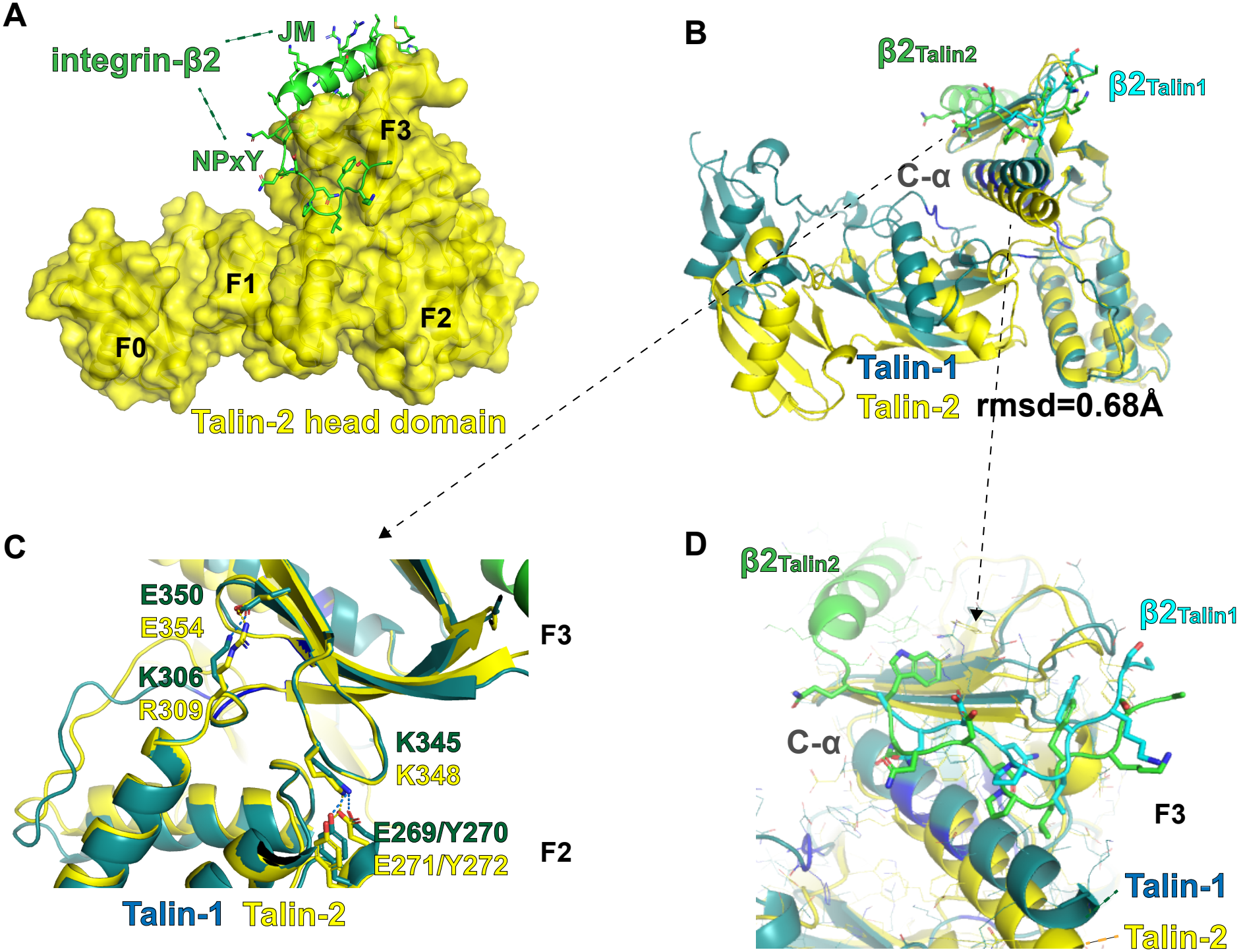
Crystal structure of the talin-2 head domain in complex with the integrin β2 cytoplasmic tail. **(A)** Overall structure of the talin-2 head domain (T2HD) in complex with the integrin β2 cytoplasmic tail containing the juxtamembrane (JM) and NPxY regions. T2HD is shown in yellow and the β2 cytoplasmic tail in green. The F0, F1, F2, and F3 subdomains of T2HD and the JM and NPxY regions of β2 are indicated. **(B)** Structural superposition of the β2-bound talin-2 and talin-1 head domains. Talin-2 and talin-1 are shown in yellow and cyan, respectively, and the corresponding β2 peptides in green and cyan. The two talin head domains superimpose with a backbone RMSD of 0.68 Å. The C-terminal α-helix (C-α) of the F3 domain is indicated. **(C)** Close-up view of the F2:F3 interdomain interface following superposition of the β2-bound talin-1 and talin-2 structures. Conserved interdomain interactions involving E269/Y270, K306, K345, and E350 in talin-1 and the corresponding residues E271/Y272, R309, K348, and E354 in talin-2 are shown. **(D)** Close-up comparison of β2 engagement with the F3 domains of talin-1 and talin-2, highlighting the altered position of the F3 C-terminal α-helix and the corresponding difference in positioning of the β2 NPxY-containing region.

We next compared the β2:talin-2 complex with our previously determined structure of talin-1 bound to the NPxY-containing region of β2 (PDB code: 8FSE). Despite the difference in β2 constructs, the two talin isoforms adopt remarkably similar overall conformations in the β2-bound state, with a backbone RMSD of 0.68 Å (**Fig. 1B**). In particular, the relative arrangement of the F2 and F3 subdomains is highly conserved. Examination of the F2:F3 interface revealed a network of conserved interdomain interactions in the two isoforms (**Fig. 1C**). In talin-1, these include interactions involving E269/Y270 and K345, K306, and E350, with structurally equivalent residues occupying corresponding positions in talin-2.^10^ Thus, β2 binding is associated with a highly conserved F2:F3 organization in talin-1 and talin-2, despite sequence differences between the two isoforms.

A notable difference, however, was observed near the C-terminal α-helix (C-α) of the F3 domain. Relative to the β2:talin-1 complex, this helix is displaced in the β2:talin-2 structure, enlarging the NPxY-binding pocket (**Fig. 1D**). This local conformational change allows the β2 tail to extend more deeply into the F3 binding site in the talin-2 complex. Thus, although the overall β2-bound conformations of talin-1 and talin-2 are highly similar, remodeling of the C-terminal region of F3 produces a distinct β2-binding environment in talin-2. The more extensive engagement of the β2 tail observed in the T2HD complex provides a structural basis for the possibility that β2 interacts more strongly with talin-2 than with talin-1.

### A unique one-residue gap distinguishes β2 in talin recognition

To examine how integrin β-tail diversity influences talin recognition, we focused on β1, β2, β3, and β7, which represent major integrin classes with distinct biological and talin-dependent functions. β1 is the most widely expressed β subunit and forms the largest integrin subfamily, whereas β3, particularly αIIbβ3, has a central role in platelet function and has served as a major model for studying talin-mediated integrin activation.^22–24^ β2 and β7 are mainly expressed in leukocytes and serve essential functions in immune-cell adhesion and trafficking.^3, 25^ Integrin-β7 serves critical roles in lymphocyte trafficking and homing.^6, 20^ Sequence alignment of the cytoplasmic tails of integrin β1, β2, β3, and β7 revealed a distinctive feature within the NPxY-containing region of β2. Whereas the corresponding sequences of β1, β3, and β7 contain an additional residue in this region, β2 contains a one-residue gap, resulting in a shorter segment immediately surrounding the NPxY motif (**Fig. 2A**). To examine how this sequence difference is accommodated structurally, we compared the β2-bound talin-2 structure with the previously reported structure of the extended β1 cytoplasmic tail bound to the talin-2 F2F3 domains (PDB code: 3G9W). The F2F3 regions of the two complexes are highly similar, with a backbone RMSD of 0.37 Å (**Fig. 2B**). Despite this overall similarity, the two β tails adopt distinct local conformations at the NPxY region. In β1, the segment from T777 to N780 spans three intervening residues, whereas the corresponding region in β2, from N749 to N751, contains only two, reflecting the one-residue deletion in β2. This difference results in a more significant outward bend in the β1 tail, while the β2 tail adopts a less bent conformation across the F3 surface. The bend conformation of the β1 tail increases the surface area presented to the talin F3 domain and allow additional contacts compared with β2. Thus, although the overall mode of talin engagement is highly conserved, the one-residue difference in the NPxY-containing region alters the local geometry of the integrin tail and may contribute to differences in talin-binding affinity among integrins β species.

**Figure 2.**
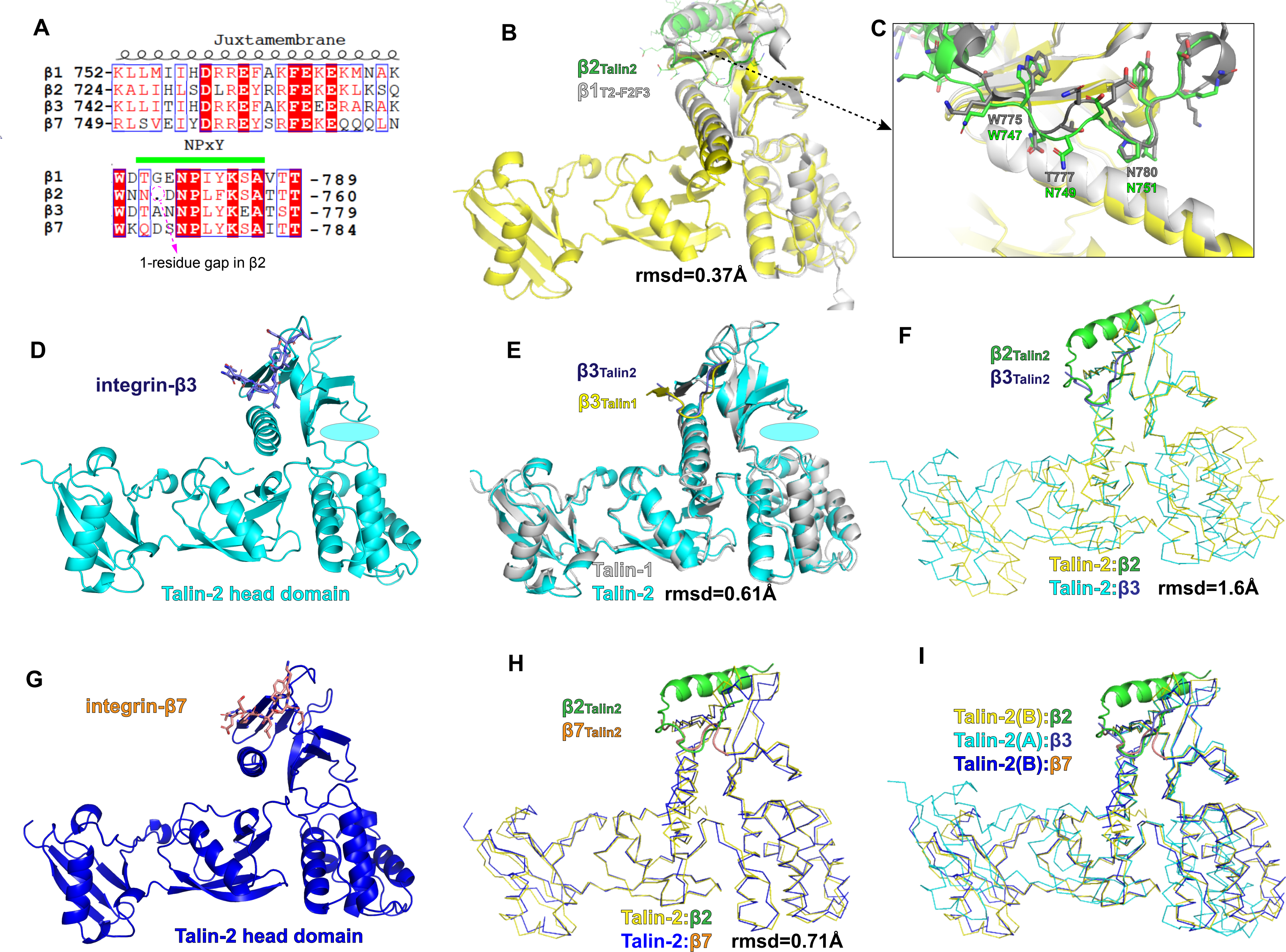
Distinct integrin β tails are associated with different talin-2 head conformations. (**A**) Sequence alignment of the cytoplasmic tails of integrin β1, β2, β3, and β7. The juxtamembrane and NPxY regions are indicated. β2 contains a one-residue gap within the NPxY-containing region relative to β1, β3, and β7. (**B**) Structural comparison of the β2-bound talin-2 head domain (T2HD) with β1:talin-2 F2F3 complex. The F2F3 regions superimpose with an RMSD of 0.37 Å. The enlarged view shows the different conformations of the β1 and β2 tails at the NPxY region (**C**). (**D**) Crystal structure of T2HD bound to the NPxY-containing region of integrin β3. (**E**) Superposition of the β3-bound talin-2 and talin-1 head domains. The two structures superimpose with an RMSD of 0.61 Å and show a similar separation between the F2 and F3 domains. (**F**) Superposition of the β2- and β3-bound T2HD structures. The two structures superimpose with an RMSD of 1.6 Å. The F2 and F3 domains are positioned close together in the β2-bound structure (Mode B) but are separated in the β3-bound structure (Mode A). (**G**) Crystal structure of T2HD bound to the NPxY-containing region of integrin β7. (**H**) Superposition of the β2- and β7-bound T2HD structures, which adopt Mode B conformation with an RMSD of 0.71 Å. (**I**) Superposition of the β2-, β3-, and β7-bound T2HD structures. The Mode B conformation is observed in both β2- and β7-bound talin-2 and the Mode A conformation in the β3-bound talin-2.

### Distinct integrin β tails are associated with different talin-2 head conformations

Previous structures of talin-1 bound to the NPxY-containing regions of β2 and β3 revealed distinct binding modes for these two integrin β tails.^10, 12^ Our T2HD:β2 structure retains an overall conformation similar to that observed in the talin-1:β2 complex, but differs substantially from the β3-bound talin-1 structure (PDB code: 6VGU). To determine whether these distinct conformations are primarily associated with the talin isoform or with the identity of the integrin β subunits, we determined the structure of T2HD bound to an integrin β3 peptide containing the NPxY region (**Fig. 2D**). Unlike the β2:T2HD structure, the F2 and F3 subdomains in the β3:T2HD structure are further separated, resulting in a clear gap between the two subdomains. Comparison with the previously determined talin-1:β3 structure shows that the two complexes are highly similar (PDB code: 6VGU), with an overall RMSD of 0.61 Å (**Fig. 2E**).

Importantly, the separation between F2 and F3 is consistent in both structures, indicating that the β3-bound conformation is highly similar between talin-1 and talin-2. In contrast, the β3- and β2-bound T2HD structures are significantly different in terms of the arrangement of the F2 and F3 subdomains (**Fig. 2F**), with an RMSD of 1.6 Å. In the β3-bound structure, F2 and F3 remain separated, whereas in the β2-bound structure the two domains are positioned much closer together. We have previously referred to these two conformations in talin-1 as Mode A (β3-bound) and Mode B (β2-bound), respectively. Thus, β2- and β3-bound talin-2 adopt conformational modes similar to the corresponding talin-1 complexes.

We next examined β7, which shares important functions with β2 integrins in hematopoietic and immune cells and has also been linked to talin-2-dependent integrin activation.^20, 26^ We then determined the structure of T2HD bound to the NPxY-containing region of β7 to compare its mode of talin-2 recognition with those of β2 and β3 (**Fig. 2G**). Interestingly, despite greater sequence similarity with β3, the β7-bound T2HD closely resembles the β2-bound conformation, with F2 and F3 directly interacting with one another. Superposition of the β7- and β2-bound structures reveals high structural similarity, with an RMSD of 0.71 Å (**Fig. 2H**). Accordingly, both β2- and β7-bound T2HD adopt Mode B, whereas β3-bound T2HD adopts Mode A. Superposition of all three T2HD complexes further highlights these two distinct conformations (**Fig. 2I**). The β2- and β7-bound structures, particularly their F2 and F3, overlap closely, whereas the β3-bound structure shows a clear distinction of F2 and F3 arrangement. These structures confirm two distinct modes of integrin recognition by talin-2 and distinguish β3 from the closely related β2- and β7-bound conformations. Interestingly, previous studies showed that both αLβ2- and α4β7-mediated ligand binding in T cells requires talin-2 and cannot be fully compensated by talin-1. The shared Mode B conformation of β2 and β7 thus supports that β2 and β7 integrins may share a common molecular mechanism of talin recognition.

### Talin-2 S392 mediates selective recognition of β2 and β7 integrins

Sequence alignment of the F3 subdomains of talin-1 and talin-2 identified four major sequence differences near the integrin-binding surface, corresponding to residues 339, 355, 379, and 392 in talin-2 (**Fig. 3A**). In the β2-bound T2HD structure, only S392 directly contacts the integrin tail (**Fig. 3B**). In the β2:T2HD complex, S392 forms a close hydrogen-bond interaction with β2 N748 (**Fig. 3C**). In contrast, the corresponding residues in the β3:talin-1 complex are far apart with no comparable interaction.

**Figure 3.**
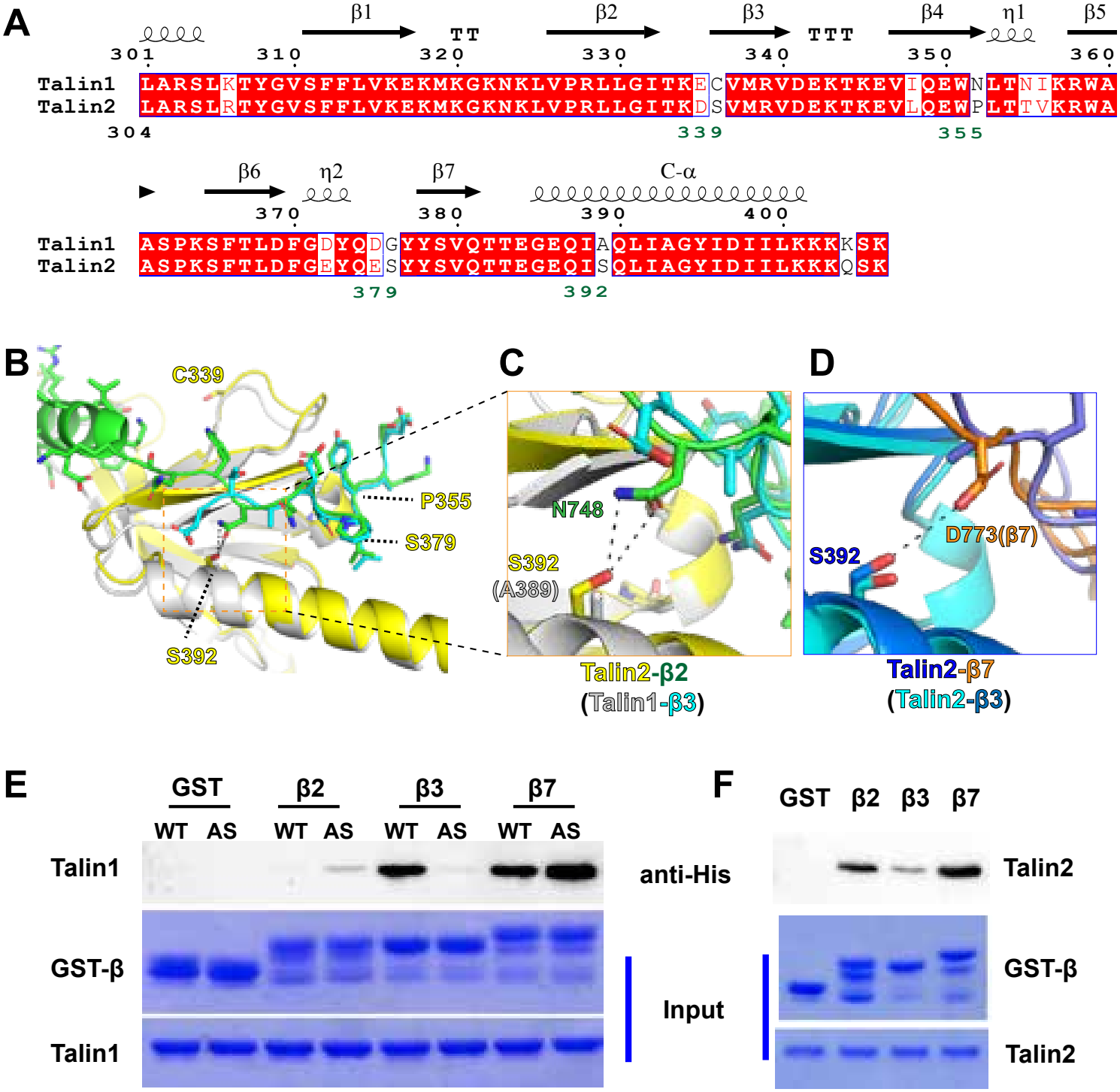
Talin-2 S392 contributes to selective recognition of β2 and β7 integrins. (**A**) Sequence alignment of the F3 domains of talin-1 and talin-2. Secondary-structure elements are shown above the alignment. Four sequence differences near the integrin-binding region, corresponding to C339, P355, S379, and S392 in talin-2, are indicated. (**B**) C339, P355, S379, and S392 are shown in the β2-bound T2HD structure. (**C**) Enlarged view of the interaction surrounding talin-2 S392 in the β2-bound structure. S392 forms a hydrogen bond with β2 N748. The corresponding residues in the talin-1:β3 structure do not form a corresponding interaction. (**D**) Enlarged view of the β7:talin-2 interface showing the interaction between talin-2 S392 and β7 D773. The corresponding β3:talin-2 structure is shown for comparison. (**E**) GST pull-down analysis of β2, β3, and β7 cytoplasmic tails with wild-type talin-1 (WT) or a talin-1 mutant AS (A389S). (**F**) GST pull-down analysis of β2, β3, and β7 cytoplasmic tails with talin-2.

Notably, a similar interaction is present in the β7:talin-2 structure, in which β7 D773 is positioned to interact with talin-2 S392 (**Fig. 3D**). Thus, despite the one-residue gap in β2 and the overall sequence differences between the β2 and β7 cytoplasmic tails, both integrins form a similar interaction with S392 of talin-2. This conserved contact identifies S392 as a potential determinant of integrin selectivity between the two talin isoforms.

We then performed pull-down assays to further validate the role of S392 (**Fig. 3E**). Talin-1 showed the strongest interaction with β3, followed by β7, whereas binding to β2 was weaker. This binding pattern is consistent with previous reports and the structural differences among the integrin tails.^10^ In particular, the one-residue gap in β2 shortens the NPxY-containing region and may limit the extended interaction observed with talin-1, whereas β3 and β7 retain the longer segment. We replaced the corresponding alanine in talin-1 with serine. The A389S (AS) mutation increased binding of talin-1 to β2 and β7 (**Fig. 3F**). These results support a role for Serine at this position in mediating recognition of β2 and β7. We also perform a pull-down assay using talin-2 head domain with β2, β3, and β7. As expected, talin-2 showed stronger binding to β2 and β7 than to β3 (**Fig. 3G**). Together, the structural and biochemical data identify S392 as an important determinant of talin-2 recognition of β2 and β7. The conserved interaction of β2 and β7 with S392 in talin-2 provides a molecular basis for their shared preference for the Mode B talin-2 conformation, whereas β3 lacks this interaction and preferentially recognizes talin-1.

### Mutations at the isoform-specific talin residue alter β2 integrin binding

To further examine the role of the talin isoform-specific residue in β2 integrin recognition, we determined the crystal structure of the talin-1 head domain with an A389S mutation in complex with the β2 integrin tail **(Fig. 4A**). The structure of talin-1(A389S):β2 reveals a local rearrangement of β2 N748 that creates a new hydrogen bond with the Ser389 residue. The side-chain amide group of N748 shifts toward Ser389 compared with that in the wild-type talin-1:β2 structure. This new interaction resembles the H-bond observed in the talin-2:β2 structure. This result indicates that the A389S mutation in talin-1 alters the local β2-binding interface to adopt the interaction with N748 observed in talin-2:β2 complex. We then examined whether talin-1(A389S) affects β2 binding using fluorescence polarization assays (**Fig. 4B**).^10^ Indeed, the A389S mutation increases the binding affinity of talin-1 with β2 integrin tail from 42 μM to 34 μM. In addition, substitution of the corresponding S392 by alanine reduces its binding to β2 integrin (**Fig. 4C**). These results demonstrate that the Serine residue in both talin-1(A389S) and wild-type talin-2 contributes to β2 binding. Thus, the structural and biochemical data strongly support the role of the isoform-specific residue Ser392 of talin-2 in integrin-β2 recognition.

**Figure 4.**
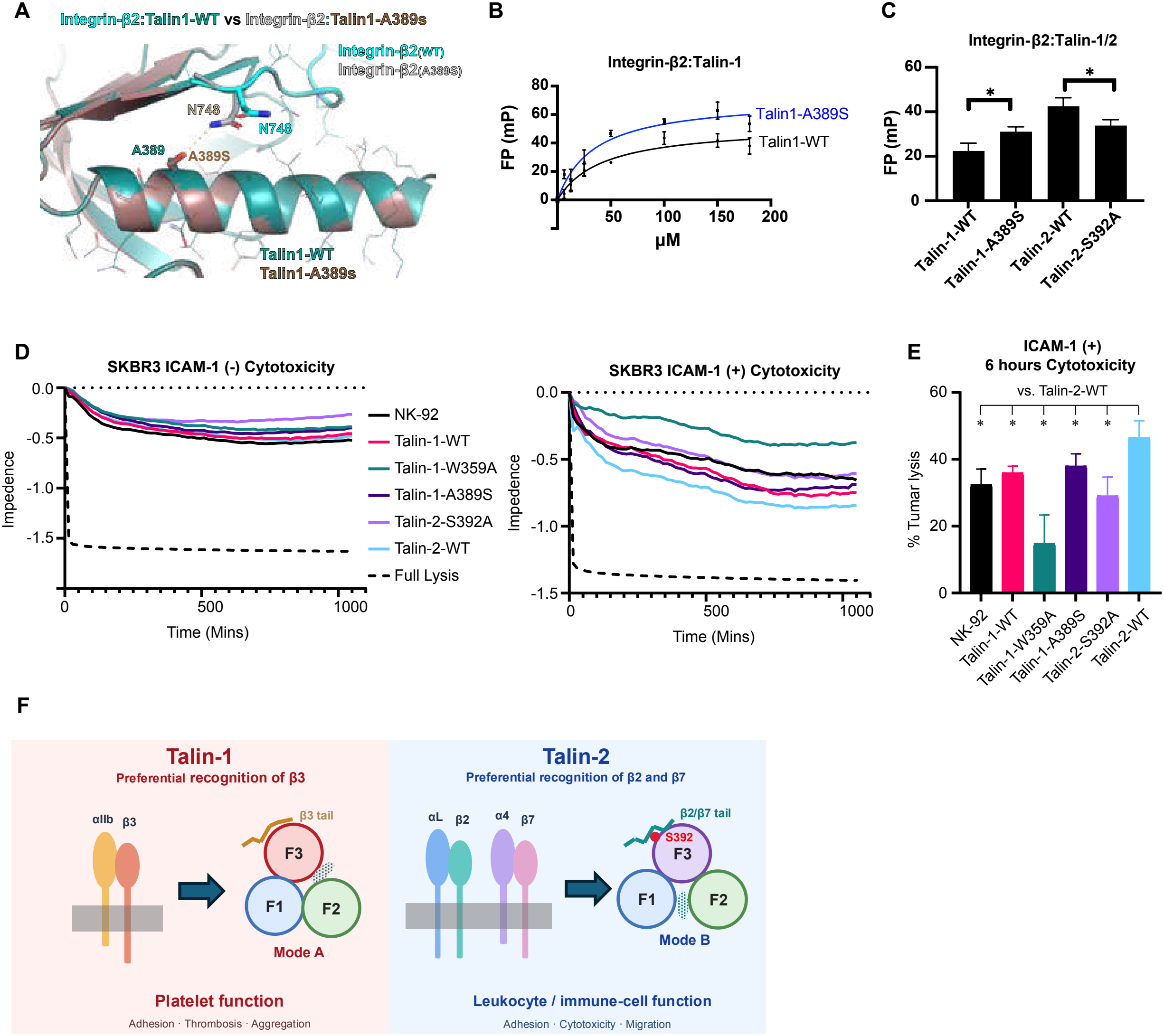
Isoform-specific recognition of integrin β2 by talin regulates NK cell cytotoxicity. **(A)** Structural comparison of integrin β2 bound to wild-type talin-1 (Talin-1-WT) and the A389S mutant (Talin-1-A389S). Superposition of the two structures reveals a local rearrangement of the β2 N748 side chain toward A389S, making a hydrogen-bond interaction resembling that of the talin-2–β2 complex. **(B)** Fluorescence polarization (FP) binding assays comparing the interaction of the integrin β2 cytoplasmic tail with Talin-1-WT and Talin-1-A389S. **(C)** Comparison of integrin β2 binding to wild-type and mutant talin-1 and talin-2 proteins, as measured by FP assays. A389S in talin-1 enhances β2 binding, whereas S392A in talin-2 reduces binding. **(D)** Real-time cytotoxicity of NK-92 cells expressing the indicated talin constructs against ICAM-1 (-) SKBR3 (left) and ICAM-1 (+) SKBR3 (right) cells. NK-92 control cells and a full-lysis reference are included. **(E)** Quantification of ICAM-1 (+) SKBR3 cell lysis at 6 h. Talin-2-WT supports greater cytotoxicity than the other constructs, whereas the S392A substitution reduces this activity. The corresponding talin-1 A389S substitution enhances cytotoxicity relative to Talin-1-WT. **(F)** A working model for isoform-preferential integrin recognition by talin. Talin-1 preferentially recognizes β3 integrins through Mode A, whereas talin-2 favors β2 and β7 integrins through Mode B. The distinct interdomain gaps in two modes are highlighted by shaded ovals. The talin-2-specific S392 residue contributes to recognition of β2/β7 integrin tails. These alternative recognition modes may contribute to the talin isoform-specificity in mediating distinct integrin functions in platelet and immune-cell responses.

### Talin-2 preferentially supports β2 integrin-dependent NK cell cytotoxicity in an isoform-specific manner

Integrin β2 is predominantly expressed in leukocytes and plays a key role in immune cell adhesion and signaling. In Natural Killer (NK) cells, Lymphocyte function-associated antigen-1, a β2 integrin (LFA-1, or αLβ2 integrin) interacts with Intercellular Adhesion Molecule 1 (ICAM-1) to mediate adhesion to target cells and form a cytolytic immune synapse.^27^ To examine whether the different binding affinities of talin-1 and talin-2 for β2 integrin affect corresponding cellular function, we performed an NK cell cytotoxicity assay. We transduced human NK-92 cells with wild-type talin-1, wild-type talin-2, talin-1(A389S), or talin-2(S392A). SKBR3, a breast cancer cell line, was treated with IFNγ to induce ICAM-1 expression as targeted cells.^28^ Cytotoxicity of NK-92 cells against SKBR3 cells was monitored using an impedance-based xCELLigence assay.^29, 30^

NK-92 cells expressing different talin head constructs exhibit similar cytotoxicity against ICAM-1 (-) SKBR3 cells, but significantly different cytotoxicity against ICAM-1 (+) SKBR3 cells (**Fig. 4D**). NK-92 cells expressing wild-type talin-2 exhibited greater cytotoxicity against ICAM-1 (+) SKBR3 cells than the NK-92-talin-1 cells. Notably, NK-92-talin-2(S392A) cells markedly reduced the cytotoxicity against SKBR3 cells. Conversely, the corresponding A389S mutation in talin-1 enhanced the talin-induced cytotoxicity compared with the wild-type talin-1, particularly during the early phase of the cytotoxicity. Talin-1(W359A), a functionally impaired talin mutant, exhibited the lowest cytotoxicity. Quantification of cell lysis of ICAM-1 (+) SKBR3 at 6 hours confirmed that wild-type talin-2 supported significantly greater cytotoxicity than the other constructs (**Fig. 4E**). These results are consistent with the effects of the mutations on β2 binding observed in the FP assays. Together, our findings indicate that talin isoform preferences and integrin-specific conformational modes define a molecular basis for the distinct roles of integrins in different cell types, particularly in regulating integrin-mediated functions in immune cells.

## Discussion

The structure of the full-length talin-binding segment of β2 tail bound to the intact talin-2 head reveals both conserved and isoform-specific features of β2 recognition. Overall, the β2:T2HD complex retains the Mode B conformation previously observed in the β2:talin-1 structure, in which the F2 and F3 subdomains are closely associated with extensive interactions.^10^ This arrangement differs markedly from the Mode A conformation of the β3:talin-1 complex, in which the F2:F3 interface is open. Thus, the overall β2-associated talin conformation is conserved between talin-1 and talin-2. However, the new structure also reveals an interesting local difference within the F3 integrin-binding site. In β2:T2HD, the cavity between the C-α helix and the β5 strand is substantially wider than in the previous β2:talin-1 structure **(Fig. 1D**), allowing the β2 NPxY-containing region to insert more deeply into the F3 binding groove.^12^ Interestingly, when the F3 domains are compared independently, this local cavity conformation more closely resembles that of the β3:talin-1 complex (**Sup Fig. 1**). The β2:talin-2 complex therefore combines a β2-associated Mode B global conformation with an F3 binding site that locally resembles the β3-bound state. This combination may provide a structural basis for the enhanced interaction of β2 with talin-2, suggesting that integrin specificity is determined by a combination of overall talin-head mode and the local integrin-binding pocket conformation. Our results thus provide a molecular mechanism by which closely related talin isoforms preserve integrin-specific binding modes while fine-tuning their affinity for distinct β subunits.

Our structures further validate the FERM fold as the functional architecture of the integrin-β-bound talin head. Alternative non-FERM conformations have been observed in previous structures of isolated talin-1 and talin-2 head domains with various truncations.^31, 32^ In contrast, all structures containing an intact talin head bound to integrin β tails, including the β2-, β3-, and β7-bound talin-2 structures presented here, adopt a bona fide FERM-folded architecture.^10, 12^ Although the positions of F2 and F3 differ between Modes A and B when interacting with different integrin β subunits, the overall FERM-folded scaffold is preserved in all of these structures. Together with previous integrin-bound talin-1 structures, our data indicate that formation of the FERM fold is a conserved feature of the functional, integrin-engaged talin head, independent of talin isoform or integrin β subunit.

The functional significance of talin isoform-specific integrin binding is strongly supported by the NK-cell cytotoxicity assays. LFA-1-mediated adhesion to ICAM-1 on target cells is essential for cytolytic synapse formation with the NK cells for effective cell killing. Our results show that talin-2 mediates greater NK-cell cytotoxicity than talin-1 against SKBR3 cells in an ICAM-1-dependent manner. Importantly, the reciprocal talin-1-A389S and talin-2-S392A mutations produced opposite effects on cytotoxicity, consistent with their effects on β2 binding. Interestingly, the increase in cytotoxicity with talin-1-A389S is limited to early time points and did not reach the activity of wild-type talin-2, suggesting that additional isoform-specific interactions or differences in integrin signaling and adhesion events may also contribute to maintaining NK-cell adhesion and cytotoxicity. The physiological relevance of isoform-specific residues is also supported by disease-associated mutations in talin, including TLN2 S339L and TLN1 P229S and L353F, which have been linked to impaired integrin binding or talin function.^33–37^

Based on these findings, we propose a working model for talin isoform-specific integrin recognition (**Fig. 4F**). Although talin-1 and talin-2 both adopt Mode A when bound to β3 integrin and Mode B when bound to β2 integrin, the two isoforms exhibit distinct binding preferences, with talin-1 favoring β3 and talin-2 favoring β2 and β7 integrins. Ser392 in talin-2 is essential for the selective recognition of β2 and β7 integrin tails. These distinct preferences may contribute to specific talin-mediated integrin functions, with talin-1 favoring β3 integrin through a Mode A configuration in platelet adhesion and thrombosis, and talin-2 favoring β2 and β7 integrins through a Mode B configuration in immune cell functions. Together, our findings provide a structural and functional link between talin isoform-specific integrin recognition and the distinct roles of integrins in various cell types, particularly in immune cell functions.

## Acknowledgements

We thank the beamline staff at AMX and FMX of the National Synchrotron Light Source II, Brookhaven National Laboratory. This work was supported by NIH grant GM119560 (to J.W.), Pennsylvania Department of Health grant 4100085739 (to J.W.) and NCI Cancer Center Support Grant CA06927 (to Fox Chase Cancer Center).

## Author contributions

T.G., I.G., and A.D. performed protein expression and purification, crystallization, and X-ray data collection. T.G. and B.S. performed biochemical binding assays. T.G. and J.W. determined and analyzed the crystal structures of talin-2 bound to integrin β2, β3, and β7 tails and the talin-1 A389S mutant bound to β2. T.G. and J.W. designed and performed the structure-based mutagenesis and binding analyses. N.A.M. and K.S.C. contributed to the design of the NK-cell cytotoxicity experiments, and N.A.M. performed the cellular assays and data analysis. T.G. and J.W. interpreted the structural, biochemical, and functional results. T.G. and J.W. wrote the manuscript. J.W. conceived and supervised the project.

## Materials and Methods

### Plasmid construction

Talin-1 and talin-2 head domains were subcloned into a modified, His6-tagged pET28a vector. The cytoplasmic tails of β2, β3 and β7 integrins were subcloned into the GST-tagged pGEX-5X-1 vector. For crystallization, talin-1 head domain (THD, residues1-433), with the F1 loop deleted (residues 139-168) and talin-2 head domain (T2HD, residues1-436), with the F1 loop deleted (residues 140-169), was subcloned into a modified pET28a vector, in which the His6-tag and the linker were removed. Truncated cytoplasmic tails of different human β-integrins (residues 728-757 of β2, residues 741-750 of β3, and residues 751-785 of β7) were fused to the N terminus of the corresponding talin head domains. Point mutations were generated with site-directed mutagenesis. All constructs were confirmed by automated DNA sequencing.

### Protein purification

The His6-tagged proteins and GST-tagged proteins were expressed and purified as described previously.^38, 39^ Briefly, *E. coli* BL21(DE3) transformed with modified pET28a-THD constructs or pGEX-5X-1-integrin β tail constructs were cultured in LB medium containing 50 µg/ml kanamycin or 80 µg/ml ampicillin in shaking flasks at 200 rpm and 37℃. After the OD_600_nm reached 0.7, 0.2 mM isopropyl-D-1-thiogalactopyranoside (IPTG) was added to the flasks to induce protein expression. The cell culture was then grown overnight at 16℃ for His6-tagged protein production, or 3h at 37℃ for GST-tagged protein production. After spinning down, the bacteria pellets were resuspended with 20 mM tris(hydroxymethyl)aminomethane (Tris), pH 7.5, 500 mM NaCl for His6-tagged proteins, or 20 mM Tris pH 7.5, 100 mM NaCl, 2 mM dithiothreitol (DTT) for GST-tagged proteins. After homogenizing with EmulsiFlex-C3, the supernatant was collected and applied to HisTrap FF columns (GE LifeSciences) or GSTrap HP columns (GE LifeSciences) for purification with an ÄKTA Purifier system (GE Healthcare). The His6-tagged talin head proteins were further purified with Resource S column (GE LifeSciences). The expression of untagged proteins (β2-T2HD, β3-T2HD, β7-T2HD, and β3-THD-A389S) was performed as described for His6-tagged protein expression. The cell pellet was collected and resuspended with 20 mM 4-(2-hydroxyethyl)-1-piperazineethanesulfonic acid (HEPES), pH 7.0, 80 mM NaCl, 2 mM DTT. The cell extract generated by EmulsiFlex-C3 was loaded to Hi Prep SP XL 16/10 (Cytiva) and Resource S (GE LifeSciences) for purification using an ÄKTA Purifier system (Cytiva).

### Crystallization and structure determination

Crystallization was carried out with the hanging-drop vapor diffusion method at 4℃. The β2-T2HD protein was concentrated to 12 mg/ml, and crystals were obtained from a well solution containing 8% (w/v) polyethylene glycol (PEG) 4000, 16 mM dithiothreitol (DTT), 0.1 M sodium citrate, 0.2 M sodium acetate. The β3-T2HD protein was concentrated to 28 mg/ml, and the crystals were obtained from a well solution containing 100 mM 2-(N-morpholino) ethanesulfonic acid (MES), pH 6.5, 10% PEG 5000, 10% 2-propanol. The β7-T2HD protein was concentrated to 10.29 mg/ml, and crystals were obtained from a well solution containing 0.1 M Mg formate, 12% PEG 3350, 5 mM tris(2-carboxyethyl)phosphine (TCEP). The β2-THD(A389S) protein in buffer 20 mM HEPES, pH 7.0, 150 mM NaCl, and 2 mM DTT was concentrated to 11.38 mg/ml. The β2-THD(A389S) crystal was obtained by micro-seeding using crystals of β2-THD (Y270E) (PDB: 8T0A) with the hanging drop containing a well-solution of 10% PEG3350, 0.1M Li3 citrate. X-ray diffraction data were collected at the Brookhaven National Laboratory NSLS-II AMX or FMX beamlines. The crystal structures were determined by molecular replacement using β3-THD structure (PDB: 6VGU) or β2-THD structure (PDB: 8FSE) as a model. The structures were refined by COOT and Phenix. The final atomic coordinates and structure factors have been deposited to Protein Data Bank with the accession numbers of 38TE (β2-T2HD), 38TH (β3-T2HD), 38TK (β7-T2HD) and 39MT (β2-THD(A389S)).

### GST pull-down

The pulldown assay was performed as described previously.^39^ Purified His-tagged proteins (talin-1 head and talin-2 head) and GST-β tail (β2, β3 and β7) containing the entire cytoplasmic sequence or GST proteins were mixed in binding buffer (50 mM Tris, pH 7.5, 100 mM NaCl, 2 mM DTT) to a final volume of 200 μl at a concentration of 5.3 µM and 7.9 µM respectively. After being on ice for 15 min, the protein mixture was incubated with glutathione agarose beads (Invitrogen, G2879), which were pre-equilibrated with binding buffer. The protein-beads mixtures were left rotating for 1h at 4 ℃. The supernatant was removed, and the beads were washed three times with binding buffer. 50 μl elution buffer (50 mM Tris, pH 7.5, 100 mM NaCl, 2 mM DTT, 20 mM reduced glutathione) was added to the beads to elute the beads-binding proteins. The samples were analyzed by Coomassie staining of SDS-PAGE or Western Blotting. Anti-His (Sigma) was used for the detection of His6-tagged THD proteins. An iBright 1500 (Invitrogen) was used to expose the Western blotting membrane.

### Fluorescent polarization

The fluorescence polarization assay was described previously.^38, 40^ The talin head protein solutions (in 20 mM Tris pH 8.0, 100 mM NaCl, 2 mM DTT) were set up at a series of concentrations. 20 nM FITC-β2 (Genemed Synthesis, Inc.) or FAM-β3 (Genemed Synthesis, Inc.) were mixed with talin head protein solutions or buffer only to generate the final buffer condition of 20 mM Tris pH 8.0, 100 mM NaCl, 2 mM DTT, 0.05% Tween-20. After incubating on ice for 3 min, 20 µl mixture was aliquoted to a 384-well plate (Corning, 3573) for measurement. The data were measured by Perkin Elmer Envision Plate Reader with FITC FP 480 nm as the excitation filter and a pair of FITC FP P-pol 535 filters as emission polarization filters. FP signals were normalized by subtracting the background signal generated by the mixture of labeled peptide and buffer. All the data were fitted to a single-site (saturating) binding model using Prism 10. All the data points were presented by means of triplicates, with error bars representing ±SD.

### Cell line construction

To create NK-92 lines expressing talin head constructs, Talin-1 head domain (residues 1-430), Talin-2 head domain (residues 1-436), and their various mutations (T1-AS:A389S, T1-WA:W359A and T2-SA:S392A) were cloned into the pBMN-IRES-EGFP vector (Garry Nolan, Stanford University). As described previously, retroviral particles were generated using amphotropic Phoenix packaging line (Garry Nolan, Stanford University) and then transduced into NK-92 cells. After six days, stable EGFP-positive cells were sorted from the transduced line in the FCCC Cell Sorting Facility and cultured for downstream assays.

### Cell killing assay

NK-92 cells were passed every 3-4 days in NK cell growth media consisting of Alpha-MEM, 100U/mL recombinant human IL-2 (teceleukin, Hoffman-La Roche Inc., generously provided by the Biological Resources Branch of NCI-Frederick) and other supplements, as previously described. SKBR3 cells were cultured in McCoy’s medium supplemented with 10% FBS. For staining of LFA-1, total relative LFA-1 levels in cell lines were determined using an HI111 anti-CD11a antibody (BD), while active LFA-1 was stained using an m24 anti-CD11a/CD18 antibody (BioLegend) as previously reported^41^, then measured with FACS. SKBR3 cells were transferred to fresh growth media supplemented with 1 to 1000 U/mL of IFN-γ for 48 hours prior to any functional assays^42^. ICAM-1 levels were verified using the HA58 anti-ICAM-1 antibody (Invitrogen) and analyzed by FACS. To assess cytotoxicity of adherent target cells over time, xCELLigence real-time cell analysis (RTCA; Agilent Technologies) was employed, as previously described.^43^. 48 hours after 100U/mL IFN-γ or vehicle treatment, cells were washed twice, dissociated using an EDTA-containing wash buffer, resuspended in growth media, and plated onto E-16 plates (10,000 cells/well). Cytotoxicity assays were performed the following day at a 5:1 effector to target (E:T) ratio of NK-92 cells in a 50:50 mixture of NK cell growth media and target cell growth media to minimize NK cell-independent disassociation of SKBR3 cells from the wells. Figure assembly was done in Prism v10.3 (Graphpad). Flow cytometry data were collected on a FACSAria II in the FCCC Cell Sorting Facility and analyzed in Flowjo X (BD). Linear regression analysis was done using the SciPy Python library.

### Quantification and statistical analysis

COOT, PHENIX, and REFMAC were used to process and refine the crystallographic data. In fluorescent polarization assays, data were normalized by subtracting the background signal generated by buffer only. Data represent the mean of triplicates, and error bars represent ±SD. The statistical significances were determined using unpaired two-tailed t-test. In the cell lysis assay, normality of the data was confirmed using the Shapiro-Wilk test. Statistical comparisons were performed using unpaired two-tailed t-test. Statistical significance was defined as * for *p* < 0.05 and ** for *p* < 0.01.

---

**Table 1.** Data collection and refinement statistics.

|  | **β2L-Talin2** | **β3-Talin2** | **β7-Talin2** | **β2-Talin1(A389S)** |
|---|---|---|---|---|
| **PDB ID** | 38TE | 38TH | 38TL | 39MT |
| **Wavelength (Å)** | 0.97934 | 0.97936 | 0.97934 | 0.9199 |
| **Resolution (Å)** | 2.1 | 2.35 | 2.24 | 1.77 |
| **Space group** | P 61 2 2 | P 1 | P 1 | P 21 21 21 |
| **Unit cell (Å, °)** | 68.64, 68.64, 514.264<br>90, 90, 120 | 56.526, 64.125, 67.591<br>93.56, 92, 95.23 | 56.5, 65.065, 67.173<br>93.82, 91.73, 95.26 | 110.61, 67.03, 68.42<br>90, 90, 90 |
| **Unique reflections** | 43925 (2704) | 36297 (2017) | 45108 (2485) | 49999 (2652) |
| **Multiplicity** | 39.4 | 2.9 | 3.6 | 14.0 |
| **Completeness (%)** | 99.99 (100.00) | 92.28 (72.45) | 98.25 (96.99) | 100 (100) |
| **Mean I/sigma(I)** | 12.6 | 4.0 | 8.2 | 6.9 |
| **Wilson B-factor** | 37.18 | 53.48 | 43.41 | 20.5 |
| **R-merge** | 0.328 | 0.103 | 0.09 | 0.36 |
| **Reflections used in refinement** | 43925 (2704) | 36297 (2017) | 45108 (2485) | 49999 (2652) |
| **Reflections used for R-free** | 2186 (125) | 1902 (102) | 2452 (147) | 2547 (126) |
| **R-work** | 0.2084 (0.3411) | 0.2350 (0.3359) | 0.2392 (0.3710) | 0.1990 (0.3150) |
| **R-free** | 0.2406 (0.3560) | 0.2812 (0.3766) | 0.2713 (0.4102) | 0.2281 (0.3363) |
| **Number of non-hydrogen atoms** | 3679 | 6239 | 6191 | 3496 |
| **macromolecules** | 3341 | 6174 | 6032 | 3056 |
| **ligands** | 0 | 0 | 10 | 0 |
| **solvent** | 338 | 65 | 149 | 440 |
| **Protein residues** | 410 | 765 | 748 | 380 |
| **RMS(bonds) (Å)** | 0.007 | 0.005 | 0.002 | 0.006 |
| **RMS(angles) (°)** | 0.85 | 0.75 | 0.50 | 0.81 |
| **Ramachandran favored (%)** | 98.03 | 94.32 | 96.20 | 98.67 |
| **Ramachandran allowed (%)** | 1.72 | 5.55 | 3.40 | 1.33 |
| **Ramachandran outliers (%)** | 0.25 | 0.13 | 0.41 | 0 |
| **Rotamer outliers (%)** | 2.73 | 5.51 | 1.83 | 1.80 |
| **Clashscore** | 4.51 | 8.69 | 4.91 | 1.97 |
| **Average B-factor** | 48.85 | 69.67 | 59.30 | 25.42 |
| **macromolecules** | 48.92 | 69.81 | 59.49 | 24.65 |
| **solvent** | 48.15 | 56.24 | 49.87 | 30.76 |

Statistics for the highest-resolution shell are shown in parentheses.

**Supplemental Figure 1.**
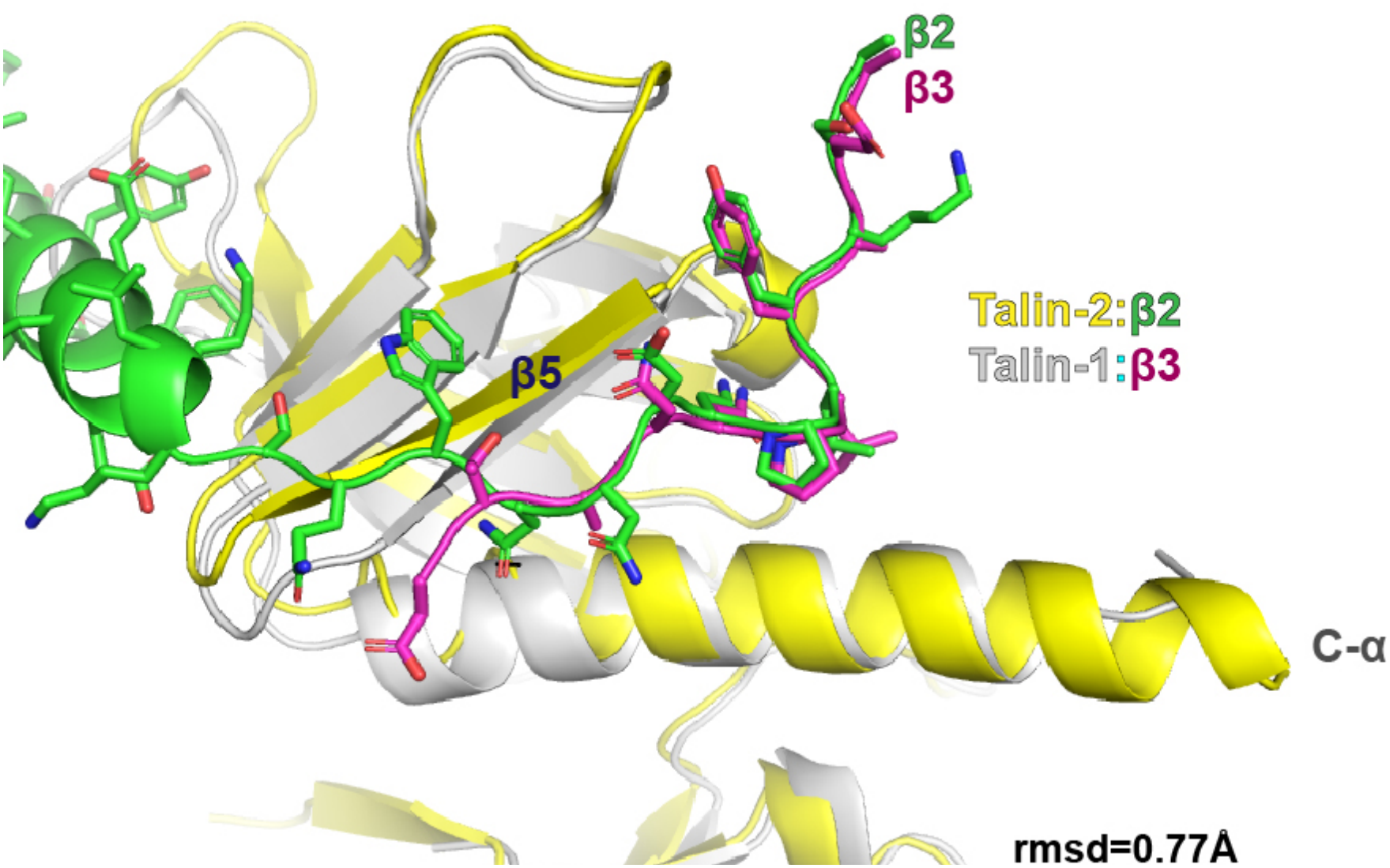
Superposition of the F3 subdomain from T2HD:β2 and THD:β3 (PDB code: 6vgu). The F3 subdomains from T2HD:β2 and THD:β3 are colored in yellow and gray, respectively. C-α helix and β5 strand are indicated.

